# Microglia-selective knockdown of complement C1q mitigates glioma chemoradiation-induced cognitive impairment

**DOI:** 10.64898/2026.12.16.774587

**Authors:** Robert P. Krattli, Devyani Swami, Sanad M. El-Khatib, Krishnadev Lakshminarayanan, Andrea J. Tenner, Munjal M. Acharya

## Abstract

Protecting cognitive function during glioma treatment while limiting normal brain injury without diminishing tumor control is an unmet medical need. The functional impact of selectively disrupting microglial complement signaling in mitigating cognitive injury during glioma chemoradiotherapy, without compromising tumor control, remains unclear. Here, we investigated the impact of the microglia-derived upstream complement cascade component, C1q, on neurocognitive function in an immunocompetent, orthotopic glioma model. Microglia-selective C1q-deficient and wild-type (WT) mice bearing glioma received cranial radiotherapy (RT) or RT with concomitant and adjuvant temozolomide (TMZ) to model the Stupp protocol. Tumor imaging and survival analyses were coupled with recognition-memory testing, hippocampal biomarker immunofluorescence, and targeted transcriptomic profiling. Microglial C1q deletion preserved recognition memory following either treatment and attenuated astrogliosis and microglial activation. These changes accompanied preservation of hippocampal synaptic density compared to the irradiated WT brains. Transcriptional analyses revealed treatment-dependent remodeling of neuroimmune, synaptic, and neurovascular-associated programs, rather than generalized inflammatory suppression. Neuroprotection in tumor-free mice receiving chemoradiotherapy further supported a treatment-associated effect independent of tumor presence or growth. Importantly, RT or RT-TMZ-exposed C1q-deficient and WT mice exhibited no detectable differences in tumor burden or survival post-treatment. Together, this mechanistic study identifies microglial C1q as a novel, tractable contributor to brain injury during glioma chemoradiotherapy. Targeting CNS-derived C1q warrants pharmacologic investigation as an adjunctive approach to prevent normal tissue toxicity and protect cognitive function, with durable tumor control and therapeutic timing remaining essential considerations to support the future clinical translation.

**SIGNIFICANCE:** Microglial-selective knockdown of complement C1q preserves cognition and attenuates brain injury following glioma chemoradiotherapy without compromising tumor control, supporting CNS complement targeting as a novel strategy to improve a treatment’s therapeutic index.

## INTRODUCTION

Cranial radiotherapy (RT) with concomitant and adjuvant temozolomide (TMZ) is a standard of care for glioblastoma treatment, providing a survival benefit over RT alone (1, 2). However, effective tumor control represents only one dimension of therapeutic outcome. Treatment-associated injury from spillover irradiation and systemic chemotherapy to surrounding normal brain tissue can compromise cognitive function (3). Thus, interventions to protect brain function without diminishing antitumor efficacy remain an unmet medical need. Preclinical studies implicate persistent neuroinflammation and synaptic loss in RT-induced cognitive dysfunction, highlighting disrupted glial-neuronal interactions as potentially tractable drivers of RT-induced normal tissue toxicity (4–7). Defining the cellular and molecular mechanisms that sustain RT-induced neuroinflammation during glioma treatment could reveal strategies to improve the therapeutic index of chemoradiotherapy.

Microglia are central regulators of CNS immune surveillance and synaptic homeostasis but can also contribute to RT-associated brain injury. Pharmacologic depletion of microglia attenuates cognitive dysfunction after post-cranial RT for glioma (7, 8). However, such strategies could also inadvertently impact the peripheral immune system, including macrophages, which could compromise the overall anti-tumor efficacy (9–11). These findings raise the question of whether injury-associated pathways can be targeted without broadly disrupting microglial function. The CNS complement cascade is a compelling candidate because it couples innate immune recognition to inflammatory signaling and synaptic remodeling (6). In models of neurodegeneration, including Alzheimer’s disease (AD), aberrant activation of the CNS complement cascade drives microglia-mediated synaptic elimination, thereby linking innate immune activation to neuronal dysfunction (12).

C1q, an upstream node of the classical complement pathway, is produced predominantly by microglia in the adult mouse brain (13). Microglia-selective conditional deletion of *C1qa* markedly reduces cerebral C1q levels while largely preserving circulating levels, providing an experimental approach to distinguish the contributions of CNS-derived and peripheral complement (13). Beyond initiating complement activation, C1q also participates in dead cell and debris clearance, immune regulation, and tissue homeostasis through complement-dependent and independent mechanisms (14). Consequently, defining the contribution of microglial C1q to glioma treatment-associated brain injury is essential to establish its pathogenic role and assess the rationale for CNS-selective intervention.

We previously demonstrated that microglia-selective C1q deletion prevents cognitive deficits, microglial and astrocytic activation, and synaptic loss after a single dose (9 Gy) of cranial RT in immunocompetent tumor-free mice (4). Complement-dependent neuronal damage is further supported by pharmacologic manipulation of complement receptor 3, which prevents dendritic spine loss and cognitive impairment after acute cranial RT (15). More recently, genetic or pharmacologic antagonism of the downstream anaphylatoxin receptor C5aR1 preserved cognition and synaptic integrity after a single dose of acute (9 Gy) cranial RT, including in glioma-bearing mice without detectably compromising RT-mediated tumor control (5). These observations support a significant detrimental role of the CNS complement cascade in the irradiated brain. Nevertheless, whether microglia-selective loss of an upstream classical complement cascade component, C1q, protects the tumor-bearing brain during combined RT-TMZ treatment without interfering with tumor therapeutic response or compromising peripheral function remains unresolved.

Here, we tested the hypothesis that microglial C1q contributes to neurocognitive injury during glioma therapy and that conditional deletion of C1q preserves brain function without compromising tumor response. Using an immunocompetent orthotopic CT2A-luc glioma model, we compared microglia-selective C1q-deficient and wild-type (WT) mice after acute cranial RT or clinically relevant fractionated RT combined with TMZ. We integrated longitudinal tumor imaging and survival assessment with recognition-memory testing, hippocampal glial and synaptic analyses, and targeted transcriptional profiling. Our findings demonstrate that microglial C1q deletion preserves recognition memory and synaptic density while reducing gliosis, without affecting RT or RT-TMZ-mediated tumor control. These results support further investigation of CNS complement modulation as an adjunct to glioma chemoradiotherapy.

## MATERIALS AND METHODS

Please refer to **Supplemental Table T1** for detailed reference information for materials listed.

### Animals

All animal experimental procedures were conducted in accordance with NIH guidelines and approved by the Institutional Animal Care and Use Committee (IACUC) at the University of California, Irvine. Twelve-week-old C57BL/6J male mice (RRID:IMSR_JAX:000664), were obtained from the Jackson Laboratory, while age-matched male and female *C1qa^FL/FL^:Cx3cr1^CreERT2^* (C1q-Flox) mice were bred in-house as previously described (4). Animals were housed in standard conditions (20 °C±1 °C; 70% ± 10% humidity; 12h:12h light and dark cycle) in groups of 2-5 mice per cage. Both wild-type and transgenic mice were randomly assigned to experimental groups subjected to either single dose cranial RT or chemoradiotherapy after tumor induction.

### Experimental Design

The purpose of this study was to investigate the neuroprotective benefits of microglia-selective deletion of complement protein C1q in a clinically relevant glioma model. To achieve this conditional knockdown of C1q in microglia, we utilized the transgenic mouse model C1q-Flox as described (13). C1q-Flox and wild-type (WT) mice were implanted with a syngeneic, luciferase-expressing glioma cell line (CT2A-Luc+) and received either: no interventional cancer therapy (0 Gy), single-dose cranial RT (9 Gy), or fractionated RT combined with the chemotherapeutic drug temozolomide (RT-TMZ). WT mice without tumor or chemoradiotherapy (WT + 0 Gy) served as controls. To expand beyond our previous findings (4) we also included C1q-Flox and WT groups treated with RT-TMZ in the absence of tumor. Tumor burden and animal health were tracked over the next three to four weeks post-cancer induction, followed by cognitive testing and subsequent sacrifice for tissue analysis. Animals who reached endpoint criteria, including more than 20% decrease in body weight, severe dehydration, abnormal activity, lack of grooming, or hunched head and body postures, were euthanized with recovery of brain tissue, if possible.

### Tumor induction and growth measurements

The murine astrocytoma cell line CT2A-Luc^+^ (Sigma-Aldrich, Cat. SCC195, RRID:CVCL_ZJ60) was cultured in monolayer with Gibco^TM^ DMEM (1X) supplemented with GlutaMAX^TM^-I (FisherSci, Cat. 10-569-010) and 10% Gibco^TM^ FBS (FisherSci, Cat. 10-082-147) at 37°C and 5% CO_2_. On the day of brain cancer induction, tumor cells were first trypsinized with Gibco™ TrypLE™ Express Enzyme (FisherSci, Cat. 12-605-010), then resuspended in Gibco™ Hibernate™-A Medium (FisherSci, Cat. A1247501) at a dose concentration of 2 × 10^3^ cells per mouse, in a total volume of 2 μl, and kept on ice.

Mice were kept under constant anesthesia with 2.0% v/v inhalant isoflurane (MWI Health, Cat. 502017) on a passive scavenging anesthesia system (VetEquip, Cat. 922100) and subsequently prepared for surgery with shaved scalps that were disinfected with three rounds of alternating Betadine^®^ Surgical Scrub (Patterson Veterinary, Cat. 07-836-3379) and sterile alcohol prep pads (FisherSci, Cat. 06-669-62). An incision was made along the midline with a disposable scalpel (FisherSci, Cat. 08-927-5B), and any adherent scalp tissue was cleared away with 3% hydrogen peroxide (FisherSci, Cat. H325-500). Intracranial implantation of tumor cells was achieved using a 5 μl Hamilton syringe with a cemented needle (Hamilton, Cat. 80300) and a digital stereotaxic system (Stoelting, Cat. 51730UD), at the following coordinates: anterior-posterior (AP) +1.54 mm, medial-lateral (ML) +2.00 mm, and dorsal-ventral (DV) -3.00 mm. To optimize successful tumor cell deposition, the dose was injected in two stages, with a 60 s pause after the first microliter and a six-minute pause after the second. To minimize capillary backflow, the needle was retracted gradually at a rate of -1.00 mm DV per min. The surgical site was closed in an interrupted pattern with size 6-0 polyglactin-coated sutures (Patterson Veterinary, Cat. 07-891-0161) and tissue adhesive (Patterson Veterinary, Cat. 07-805-5031). Post-operative care included administration of fluids (lactated ringer, 1.0 ml subcutaneous, FisherSci, Cat. NC1926011) and the analgesic buprenorphine HCl (Patterson Veterinary, Cat. 510088694) diluted to 0.1 mg/kg bodyweight; both injections were performed after animals regained consciousness on a heated recovery cage.

Tumor growth was measured weekly via bioluminescence imaging (BLI) on an IVIS^TM^ Lumina S5 *in vivo* Imaging System (Revvity, Cat. CLS148588). Mice were anesthetized as described above before intraperitoneal (IP) injection with 200 µl of D-Luciferin sodium salt (GoldBio, Cat. eLUCNA) reconstituted at 15 mg/ml with Gibco DPBS (no calcium, no magnesium, Fisher Sci, Cat. 14-190-144). Peak emittance from the enzymatic activity of the luciferase expressing tumor cells was captured, visualized and quantified with Living Image Software (Revity, PerkinElmer, Cat. 128110) at approximately 10 minutes post-injection.

### Cranial radiation therapy

Following a positive confirmation of tumor (BLI ≥ 10^5^ photons/s), the relevant treatment groups were administered cranial RT using the Small Animal Radiation Therapy (SmART+) irradiator (Precision X-Ray, Inc). Mice were anesthetized as previously described and received either 9 Gy or fractionated 27 Gy (9 Gy ×3, every other day) that was attenuated with a 0.3 Copper filter, a 10×10 mm fixed collimator, and a photon spectrum of 225 kVp at 20 mA for 1 minute and 50 seconds. To minimize damage to the surrounding soft tissue of the skull, each 9 Gy treatment was delivered in 2 serial doses of 4.5 Gy in the sagittal plane after the CT-assisted positioning.

### Chemotherapy—temozolomide

The alkylating agent 3-methyl-(triazen-1-yl)-imidazole-4-carboxamide (temozolomide, TMZ, Selleckchem; Cat. S1237) was reconstituted in milli-Q water with 2% ethanol at 45°C for 15-20 minutes. The solution was prepared at both a low-(25 mg/kg) and high-dose (66.7 mg/kg bodyweight) concentration for IP injection, for a total of 6 doses over two weeks. The three low-doses were administered during the first week on alternating days starting 24hr post-RT, while the three high-doses were administered the second week, also on alternating days.

### Cognitive function (object recognition memory, ORM)

Object recognition memory (ORM) relies on functional neural connectivity between the hippocampus, perirhinal cortex, and medial prefrontal cortex, and the ORM test assesses the competency of this memory function by capitalizing on a mouse’s proclivity for exploring novelty. The ORM test was conducted in a neutral space with uniform lighting (50-70 Lux) and consistent white noise from the air filtration system. The experimental setup consisted of four, square-shaped arena boxes (33 × 33 × 33 cm), each with a thin layer of 1/8” corn cob bedding, camera recording hardware (Noldus), and tracking software (EthoVision XT 18). Mice were habituated to the empty bedding-coated arenas for 10 minutes each day over 3 consecutive days; the first habituation day provided data used to assess anxiety-like behavior (open field test, OFT). The ORM task itself consisted of three consecutive 5-minute phases: familiarization, memory consolidation, and testing. During the familiarization phase, mice were allowed to explore two identical non-porous toys placed 16 cm apart and magnetically secured in opposite corners of the arena boxes. Following this, mice were removed from the arenas and returned to their home cages for memory consolidation, while one of the familiar objects in each arena was replaced by a novel object. All objects were cleaned with 10% ethanol and thoroughly dried before every test subject interaction. After consolidation, mice were returned to the arenas and allowed to explore the novel and familiar objects for 5 minutes. Animal behavior from all phases was recorded, and the “head direction to zone” function from Ethovision XT (v18) was utilized to track the exploration time. Furthermore, to ensure unbiased analysis, time spent interacting (nose within 2 cm) with familiar vs novel objects was scored by observers blinded to the experimental conditions. The memory index (MI) was calculated for each animal using the equation:

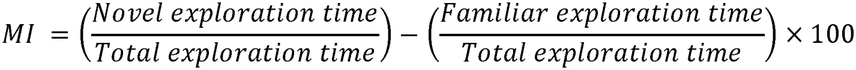

### Immunofluorescence staining, confocal microscopy and in silico analyses

Free-floating, mid-hippocampal coronal brain sections (30 µm thickness) were collected from each treatment group for immunofluorescence staining. Mouse brains were fixed in ice-cold 4% paraformaldehyde (Sigma-Aldrich, Cat. 158127) following intracardiac perfusion with heparin (10 U/ml, Sigma-Aldrich, Cat. H3149) in phosphate buffered saline (PBS, FisherSci, Cat. 14-190-144) as described previously (5). Fixed whole brains then underwent serialized sucrose gradients (10%, 20% and 30% w/v, Sigma-Aldrich, Cat. S7903) and were embedded in OCT compound (FisherSci, Cat. 23-730-571) for cryosectioning (HM525 Cryostat, Epredia^TM^, Cat. 956640).

*Astrogliosis (C3d-GFAP):* Sections were washed twice in 1x PBS diluted from 10x Gibco™ DPBS (no calcium, no magnesium, FisherSci, Cat. 14-200-075) in MQ H_2_O for 5 minutes each at room temperature (rt), followed by 10 minutes in 1x PBS with 0.1% Triton-X (TTX, FisherSci, Cat. 85111) at rt. To prevent non-specific antigen binding, sections were immersed in 10% bovine serum albumin (Sigma-Aldrich, Cat. 05470) for 45 minutes at rt and then incubated overnight at 4°C in goat anti-mouse C3d (1:250 dilution, R&D Systems, Cat. AF2655) and rabbit anti-GFAP (1:500, Biolegend, Cat. 840001) in 1% BSA. The following day, after a 1 hr rise to rt, sections were washed three times in 1x PBS for 5 minutes each, following by a 1 hr incubation at rt in donkey anti-goat AF647 (1:500, FisherSci, Cat. A21447) and donkey anti-rabbit AF 488 (1:500, FisherSci, Cat. A21206). Sections were washed again three times in 1x PBS for 5 minutes each before incubating in 1x DAPI nuclear dye (1 umol/L, FisherSci, Cat. D1306) for 15 minutes at rt. After a final round of 2 washes in 1x PBS for 5 minutes each, sections were mounted and coverslipped (1.5 thickness, FisherSci, Cat. 22-050-235) on superfrost slides (FisherSci Cat. 22-037-246) using VectaShield antifade mounting medium (VectaShield Cat. H-1000-10).

#### Microglial activation (CD68-Iba1)

Sections were washed three times, 5 minutes each, in 1x PBS with 0.3% Tween-20 (Sigma-Aldrich, Cat. 655204) at rt before incubating at rt in an ice-cold prepared 3% hydrogen peroxide and 10% methanol (FisherSci, Cat. A412) solution in PBS for 30 minutes. Sections were then washed three times in 1x PBS at rt, 5 minutes each, before treated with 4% BSA in 1x PBS with 0.3% Tween-20 for 30 minutes at rt, and then incubate overnight at 4°C in rat anti-mouse CD68 (1:500, Bio-Rad, Cat. MCA1957) and rabbit anti-Iba1 (1:500, Fujifilm, Cat. 019-19741) in 1% BSA. After 1 hr at rt, sections were washed in 1x PBS three times, 5 minutes each, before incubating in goat anti-rat AF 647 (1:1000, Abcam, Cat. Ab150159) and goat anti-rabbit AF 488 (1:500, FisherSci, Cat. A11008) in 1% BSA at rt for 1 hr. Sections were then washed in DI H_2_O for 60 s before washed with 1x PBS twice for 5 minutes each and then incubated in 1x DAPI for 15 minutes. Finally, sections were washed three times in PBS 5 minutes each before mounted onto slides as detailed above.

#### Microglial anaphylatoxin receptor (C5aR1-Iba1)

Sections were washed three times, 5 minutes each, in 1x tris-buffered saline (TBS) diluted from 10x TBS (Bioland Scientific, Cat.TBS01) with 0.3% Tween-20, followed by blocking in 4% BSA in TBS for 40 minutes at rt. Sections were then incubated in rat anti-mouse C5aR1 (1:500, Invitrogen, MA1-81761) and rabbit anti-Iba1 (1:500) in 0.1% Tween-20 and 2% BSA overnight at 4°C. Then, following 1 hr at rt, sections were washed in 1x TBS three times, 5 minutes each, before incubating in goat anti-rat AF 647 (1:1000) and goat anti-rabbit AF 488 (1:1000) for 1 hr. Sections were then washed in DI H_2_O for 60 s before washed with 1x TBS thrice for 5 minutes each and then incubated in 1x DAPI for 10 minutes. Finally, sections were washed three times in TBS 5 minutes each before mounted onto slides as detailed above.

#### Synaptic density (SV2)

Sections were washed three times, 5 minutes each, in 1x TBS and then for 10 minutes in TBS with 0.1% TTX (at rt). Sections were then immersed in 10% normal goat serum (NGS, Jackson ImmunoResearch, Cat. 005-000-121) before incubated overnight at 4°C in mouse anti-SV-2 (1:1000, DSHB, University of Iowa) in 3% NGS in TBS. After 1 hr at rt, sections were washed in 1x TBS three times, 5 minutes each, before incubating in goat anti-mouse AF 568 (1:1000, Abcam, Cat. ab175473) in 3% NGS for 1 hr at rt. Sections were washed again three times, 5 minutes each, in 1x TBS before incubating in 0.5 x DAPI for 15 minutes. Finally, sections were washed twice in TBS before mounted onto slides as detailed above.

All immunostained slides were imaged in 0.5-µm-thick intervals on a laser-scanning confocal microscope (Nikon, AX) at high resolution (2048p) with a 20x objective for glial markers (C3d-GFAP, CD68-Iba1, C5aR1-Iba1), and a 40x oil-immersion objective lens for synaptic markers (SV2). The high-resolution confocal images were processed and their immunofluorescence signal quantified as 3D volumetric surface renderings utilizing Imaris imaging software (Oxford Instruments) as described (4).

### Gene expression analysis

RNA was extracted from the hippocampus of microdissected mouse brains that were perfused with PBS-heparin as described above and then flash frozen in liquid nitrogen. Frozen hippocampi from all groups were mechanically pulverized in QIAzol Lysis Reagent (Qiagen, Cat. No. 79306) and processed according to protocol with the RNeasy Plus Universal Mini Kit (Qiagen, Cat. 73404). Quality analysis of each sample was assessed with two methodologies: spectrophotometry (Nanodrop, Thermo Fisher, Cat. 13-400-525) and an electrophoresis assay (Bioanalyzer 2100, Agilent Technologies, Waltham, MA, USA).

We used the commercially available nCounter Mouse Neuroinflammation Panel (Nanostring, Cat. XT-CSO-MNROI1-12) to evaluate neuroinflammatory gene expression across treatment groups. All procedures involving the nCounter XT Codeset Gene Expression Panel followed NanoString guidelines and were kindly performed by the Genomics Research and Technology Hub (GRTH) at the University of California, Irvine. nSolver software version 4.0 was used for data normalization for subsequent analysis. All transcriptomic analyses and data visualization were performed in R (R Foundation for Statistical Computing) using RStudio. Packages including ggplot2, ggrepel, and ComplexHeatmap were used to generate volcano plots, gene expression heatmaps, and other transcriptomic visualizations.

Circular heatmaps were generated using the circlize package to enable integrated visualization of transcriptional patterns across multiple experimental groups. Hierarchical clustering within each gene module was performed using Euclidean distance with complete-linkage clustering. Color mapping and graphical annotations were implemented using functions from circlize and ComplexHeatmap. Final figures were exported in a high-resolution TIFF format.

### Data Analysis

Analysis of data was performed using GraphPad Prism (v10.0, RRID: SCR_002798). After confirming the overall significance, the analysis of C1q knockdown and cranial irradiation was performed using two-way ANOVA and Bonferroni’s multiple comparisons test. For the tumor growth and survival analysis Lognormal Brown-Forsythe and Welch ANOVA with Dunnett’s T3 multiple comparison test was conducted. All the data are expressed as mean ± standard error of the mean (SEM), and all analyses considered a value of P≤0.05 to be statistically significant.

## Data availability

All data reported will be shared by the lead contact upon request. This article did not report the original code. The gene expression data is available via the NCBI Gene Expression Omnibus (GEO) archive, reference number GSE358308.

## RESULTS

### Microglia-selective conditional deletion of C1q does not interfere with the efficacy of brain cancer therapy

We first determined the brain cancer therapeutic response to cranial RT in the WT (C57BL/6J background) and the transgenic *C1qa^FL/FL^:Cx3cr1^CreERT2^* (C1q-Flox) mouse backgrounds. Previously, we demonstrated complete C1q ablation in the adult brain by 8 weeks of age without tamoxifen treatment or changes in circulating C1q levels (13) and that brain C1q ablation was observed following both 0 and 9 Gy cranial RT (4). To confirm that C1q deletion in microglia did not interfere with the therapeutic efficacy of brain cancer treatment, we compared tumor burden and survival between C1q-Flox and WT mice. 12-week-old male and female C1q-Flox mice and age-matched WT controls were injected with the luciferase-expressing, syngeneic astrocytoma/glioblastoma cell line, CT2A-luc, and subjected to either no interventional therapy (0 Gy), a single dose of cranial radiation therapy (RT, 9 Gy), or chemoradiotherapy to model the Stupp Protocol (RT-TMZ; **Fig. 1A**) (1, 2). Successful tumor implantation was confirmed via bioluminescence imaging (BLI) 7-10 days post tumor induction, after which an additional 3 rounds of weekly BLI were performed to assess tumor growth. Animals reaching humane endpoint criteria were euthanized and tissues harvested for analysis (see **Materials and Methods** for detailed description of the Research Design, **Fig. 1A**). RT + TMZ-treated, cancer-bearing WT and C1q-Flox mice were euthanized at approximately 70-72 days post-cancer induction.

**Figure 1.**
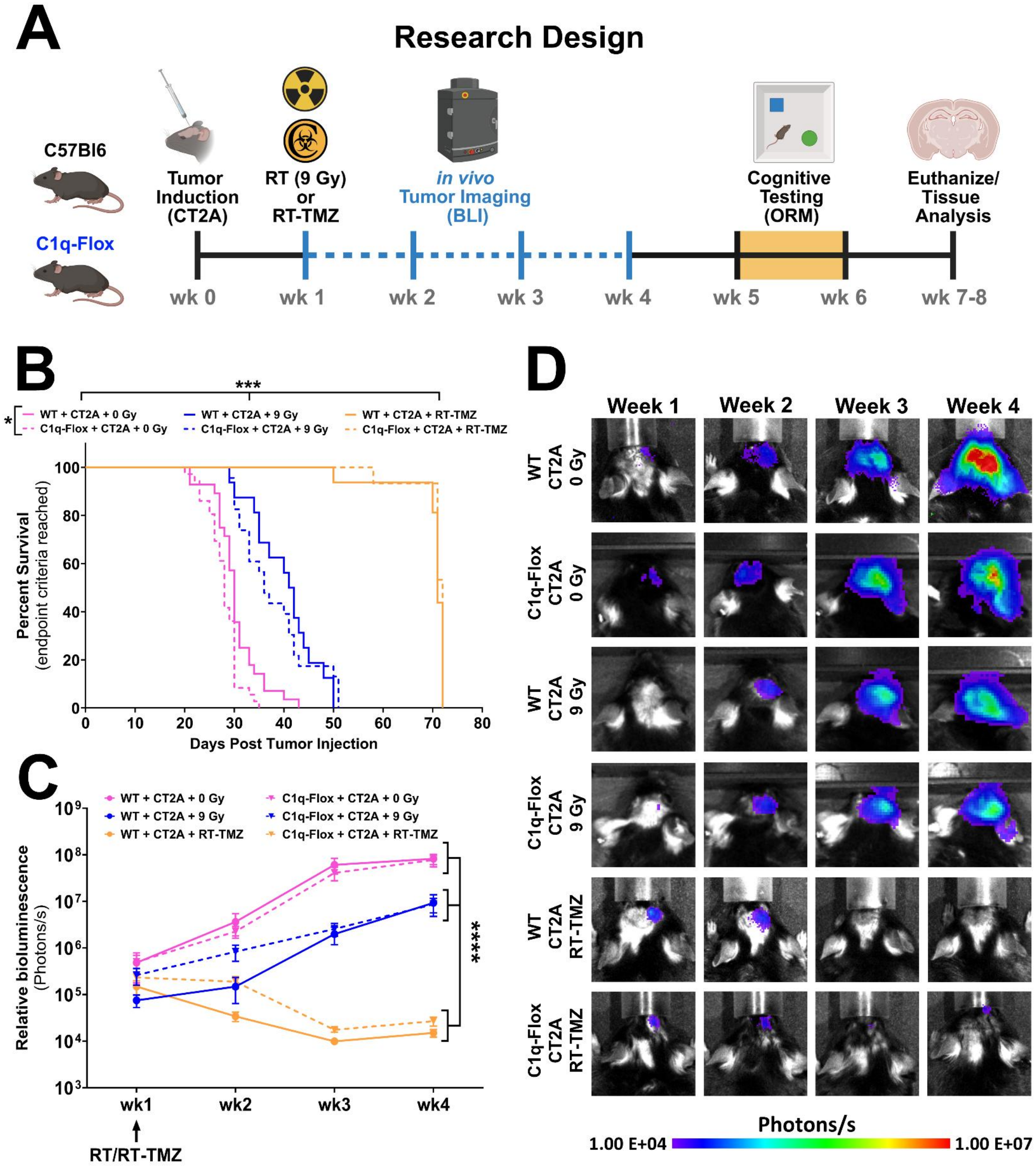
Deletion of C1q in microglia does not affect efficacy of brain cancer therapy. **(A)** Research Design: 3-month-old male and female **C1q-Flox** (*C1qa^FL/FL^:Cx3cr1^CreERT2^*) mice and age-matched C57Bl6 controls (**WT**) were injected with luciferase expressing, syngeneic astrocytoma/glioblastoma cells (**CT2A**) to induce tumor formation within the brain. After successful implantation was confirmed via *in vivo* bioluminescence imaging (**BLI**), animals received either: **0 Gy**; an acute, single-dose of head-only cranial irradiation (**9 Gy**); or the Stupp protocol, a chemoradiotherapy paradigm consisting of fractionated radiation therapy with concomitant and adjuvant temozolomide (**RT-TMZ**, see Materials and Methods for details). Four weeks following treatment, mice were administered cognitive function testing, including the Object Recognition Memory (**ORM**). Subsequently, animals were euthanized for tissue collection and analysis. **(B)** Kaplan-Meier curves comparing survival between WT (solid) and C1q-Flox (dashed) mice receiving either 0 Gy (pink), 9 Gy (blue), or RT-TMZ (orange) treatment following tumor induction. Mice were euthanized once end-point criteria were reached (see **Material and Methods**). Survival data for mice receiving Stupp regimen reflect termination of the study at 72 days post-tumor induction. **(C)** Progression of cancer growth over four weeks following implantation. Tumor burden was quantified using bioluminescence imaging (BLI) for the CT2A-*luc+* cancer measured weekly. RT or RT-TMZ treatment began after acquisition of the first week (wk1) of BLI. **(D)** Representative BLI images of tumor progression across cancer groups over four weeks post-induction. Heatmaps are standardized across images with photo emittance intensity scaled linearly. Data is presented as Mean ± SEM (*N* = 14-36 mice/group: males, *n* = 11-25 per group; females *n* = 0-14 per group), Logrank (Mantel-Cox) test with Bonferroni’s multiple comparison **(B)**, and Lognormal Brown-Forsythe and Welch ANOVA with Dunnett’s T3 multiple comparison test **(C)**. *, *P* ≤ 0.05; **, *P* ≤ 0.01; ***, *P* ≤ 0.001; ****, *P* ≤ 0.0001.

Analysis of the Kaplan-Meier survival curve revealed that both cancer-bearing WT and C1q-Flox mice receiving 9 Gy RT had significantly longer survival than mice that received 0 Gy (*P* ≤ 0.001), while WT and C1q-Flox mice receiving chemoradiotherapy (RT-TMZ) post-tumor induction survived even longer than mice receiving either 0 Gy or 9 Gy single cranial irradiation (*P* ≤ 0.001; **Fig. 1B**). Although not a large difference, unirradiated cancer-bearing WT mice survived marginally longer than their C1q-Flox counterparts (*P* ≤ 0.05). Notably, the survival for mice without tumor cells receiving either RT-TMZ or 9 Gy cranial RT did not differ significantly with or without microglial C1q.

The differences in cancer survivorship observed between treatment paradigms correspond to differences in the tumor burden post-induction (**Fig. 1C**). RT-TMZ-treated mice, irrespective of microglial C1q expression, had the lowest tumor burden compared to 0 Gy and 9 Gy mice at 4 weeks post-tumor induction (*P* ≤ 0.0001), with a substantial reduction at week 3 post-tumor induction for both C1q-Flox and WT mice. In contrast, both 0 Gy and 9 Gy irradiated mice showed a progressive increase in the tumor burden, although tumor growth was significantly slower for 9 Gy versus unirradiated (0 Gy) treatment groups at endpoint (week 4 post-implantation, *P* ≤ 0.0001). The differences in progression across treatments are depicted visually in **Fig. 1D** as heatmaps of photon emission by the CT2A-luc^+^ tumor cells. Importantly, there was no significant difference in tumor burden between WT and C1q-Flox mice receiving either 0 Gy, 9 Gy, or RT-TMZ.

### Microglia knockdown of C1q protects against chemoradiotherapy-induced cognitive impairment in brain tumor model

We investigated the neurocognitive effects of microglia-specific C1q depletion following 0 Gy, 9 Gy, or RT-TMZ in a glioma model by administering the Object Recognition Memory (ORM) test, a cortex-dependent spontaneous exploration task, at 5-6 weeks post-treatment (**Fig. 1A**). We included non-cancer WT and C1q-Flox mice treated with RT-TMZ to add cognitive function to the findings from our previous work showing neuroprotection against acute 9 Gy RT in the C1q-Flox mice (4). The first day of habituation within the open-field arena of the ORM test revealed no significant differences in exploration of the central zone (inner 30% of arena surface area) when comparing WT control mice to any of the treatment groups, indicative of no changes in spontaneous exploration or signs of neophobic behavior, irrespective of cancer induction or microglial C1q expression (**Suppl. Fig. S1**). We did not find significant difference in exploration between WT and C1q-Flox mice receiving either 0 Gy or RT-TMZ, although cancer-bearing C1q-Flox treated with 9 Gy did spend more time exploring the central zone than their WT counterparts (*P* ≤ 0.05).

Memory function was assessed by observing the differences in exploration time of the familiar and novel objects within the test arena (**Fig. 2A** and **2B**) and was then calculated as a Memory Index (MI) (**Fig. 2C**), where a positive MI indicates an exploration preference for the novel object. Control mice spent significantly more time during the test phase exploring the novel object versus the familiar object (*P* ≤ 0.0001; **Fig. 2B**). While cancer-bearing WT mice receiving either 9 Gy or RT-TMZ showed no significant preference for either object, tumor-bearing C1q-Flox mice treated with 9 Gy or RT-TMZ preferred the novel object during exploration of the arena (*P* ≤ 0.01 and 0.0001, respectively). Interestingly, tumor-free WT mice treated with RT-TMZ displayed a trend of exploratory preference for the familiar object, while those mice lacking C1q explored the novel object (*P* ≤ 0.001), similar to tumor-free WT without RT-TMZ treatment. Neither WT nor C1q-Flox tumor-bearing mice receiving no cancer treatment displayed any difference in exploration time for either object. We then derived MI to reflect the novel object recognition memory (**Fig. 2C**). Compared to controls, tumor-bearing WT mice receiving either 9 Gy or RT-TMZ had significantly lower MI scores than the WT group (*P* ≤ 0.001 and 0.01, , respectively). In addition, RT-TMZ-treated WT mice even in the absence of tumor induction showed cognitive deficit relative to WT (*P* ≤ 0.0001). In contrast, C1q-Flox + CT2A + 9 Gy, C1q-Flox + CT2A + RT-TMZ, and C1q-Flox + RT-TMZ mice had significantly improved MI scores compared to their WT counterparts under the same conditions (*P* ≤ 0.01, 0.0001, and 0.0001, respectively).

**Figure 2.**
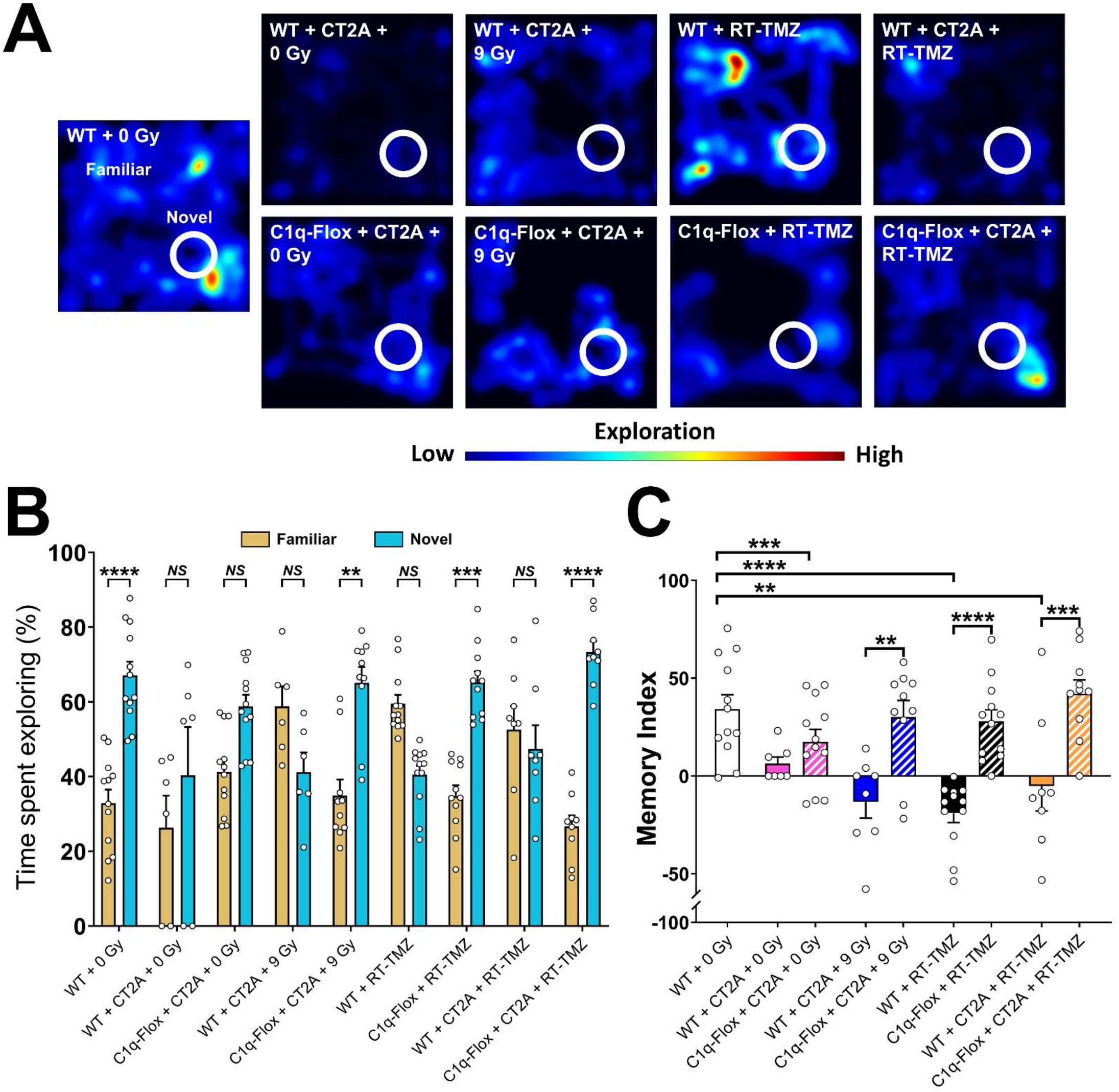
Microglia-selective knockdown of C1q protects against glioma chemo-radiotherapy-induced cognitive impairment. Representative heatmaps of mouse exploration during the Object Recognition Memory (**ORM**) task. The white circle signifies the novel object in the arena box; red intensity signifies higher exploration time, while a shift to the bluer spectrum indicates low exploration. **(A)** Graphical comparison of time spent exploring the novel versus familiar objects during ORM is displayed as percentages of total exploration time for each group. **(B)** Object recognition memory function during ORM was quantified as Memory Index (MI), which factors exploration time of the novel and familiar objects by each mouse within the arena. A positive MI score indicates preference for the novel object. Data are presented as Mean ± SEM (N = 8-12 mice/group: males, *n =* 6-8 per group; females, *n* = 0-4 per group), ANOVA, and Bonferroni’s planned multiple comparison test. *NS*, not significant; *, *P* ≤ 0.05; **, *P* ≤ 0.01; ***, *P* ≤ 0.001; ****, *P* ≤ 0.0001.

### Ablation of microglial C1q reduces neuroinflammation from chemoradiotherapy

To determine whether inhibiting microglial C1q expression tempers the neuroinflammatory microenvironment in a clinically relevant glioma therapy model, we analyzed the following markers associated with gliosis post-RT or chemoradiotherapy: astrocytic complement C3 (C3d-GFAP, **Fig. 3A**); microglial lysosomal protein CD68 (CD68-Iba1, **Fig. 3B**); and microglial C5aR1 receptor (C5aR1 -Iba1, **Fig. 3C**).

**Figure 3.**
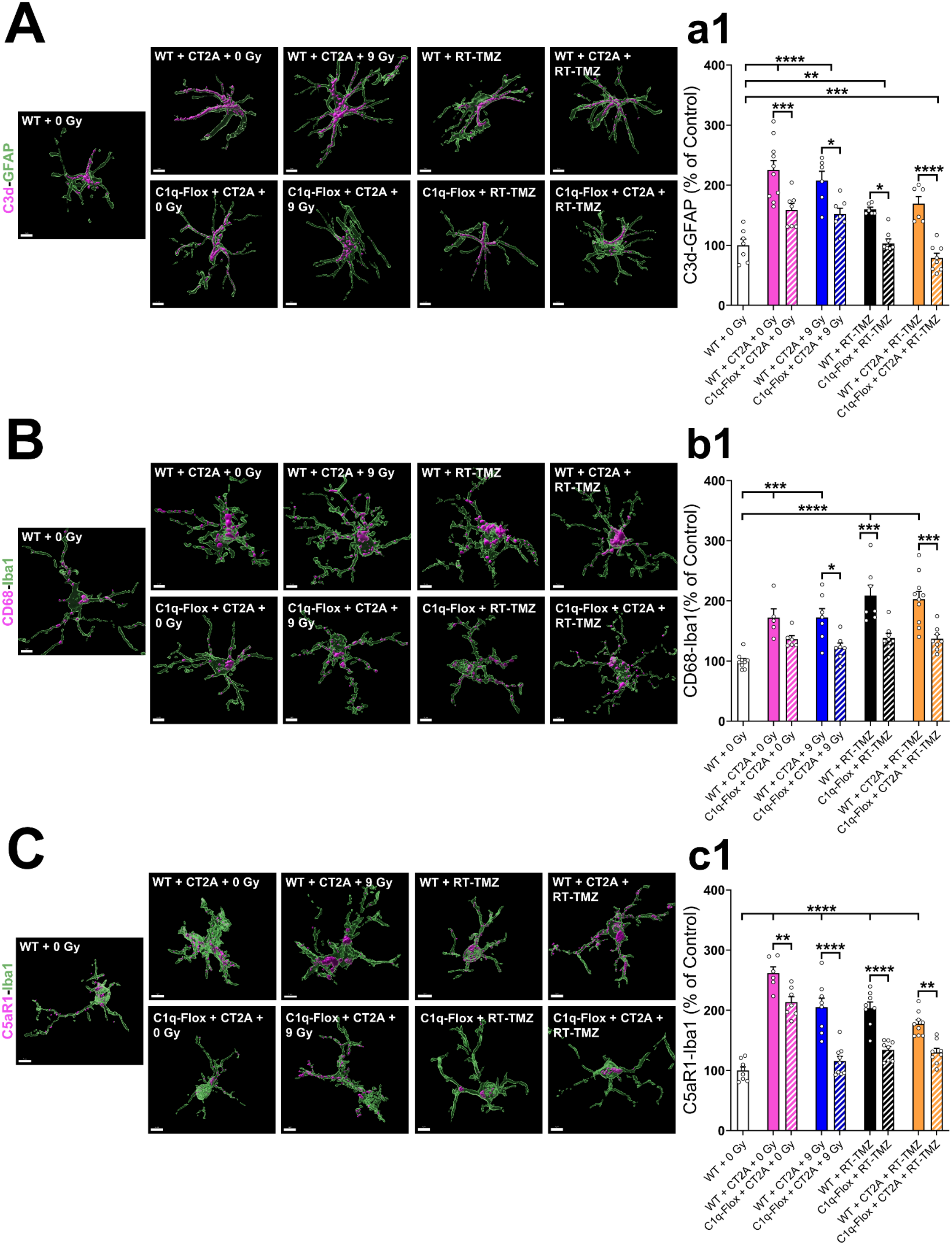
Ablation of microglial C1q reduces hippocampal neuroinflammation from glioma chemoradiotherapy. **(A, a1)** Volumetric quantification of astrogliosis in the dentate gyrus via immunofluorescence staining of complement component C3d (magenta) and glial fibrillary acidic protein (GFAP, green). Immunoreactivity of C3d-GFAP is normalized to control (WT + 0 Gy). **(B, b1)** Microglial activation was quantified in the dentate gyrus using the colocalized immuno-expression of the lysosomal CD68 (magenta) and the pan-microglia marker ionized calcium binding adaptor molecule 1 (Iba1, green). Immunoreactivity of CD68-Iba1 is normalized to control (WT + 0 Gy). **(C, c1)** Microglial expression of the receptor for complement anaphylatoxin C5a (C5aR1) in the dentate gyrus quantified as cross-labeled immunoreactivity of C5aR1 (magenta) and Iba1 (green). Immunoreactivity of C5aR1-Iba1 is normalized to control (WT + 0 Gy). Data are presented as Mean ± SEM (*N* = 3-4 mice/group), ANOVA, and Bonferroni’s planned multiple comparison test. *, *P* ≤ 0.05; **, *P* ≤ 0.01; ***, *P* ≤ 0.001; ****, *P* ≤ 0.0001. Scale bar, 5 µm **(A-C)**.

WT mice induced with tumor and receiving either 0 Gy, 9 Gy, or RT-TMZ had significantly higher astrocytic expression of C3 in the hippocampus compared to control mice (*P* ≤ 0.0001, 0.0001, and 0.001, respectively; **Fig. 3A, a1**), with a similar increase observed in the tumor-free WT + RT-TMZ treatment group (*P* ≤ 0.05). The increased astrogliosis was significantly reduced (∼30-50%) in cancer-bearing C1q-Flox mice treated with either a single acute dose of cranial RT or chemoradiotherapy (*P* ≤ 0.05 and 0.0001, respectively), as well as in the unirradiated C1q-Flox glioma mice (*P* ≤ 0.001). C1q-Flox mice receiving RT-TMZ without cancer also had lower astrocytic C3 expression compared to their WT counterparts (*P* ≤ 0.05).

Compared to control mice, microglial CD68 expression was significantly higher in cancer-bearing WT mice who received 0 Gy, 9 Gy, or RT-TMZ (*P* ≤ 0.001, 0.001, and 0.0001, respectively; **Fig. 3B, b1**). Immunoreactivity was also elevated in the non-cancer WT mice treated with RT-TMZ (*P* ≤ 0.0001). C1q-Flox mice induced with cancer and exposed to single 9 Gy RT or chemoradiotherapy had significantly lower CD68-Iba1 immunoreactivity than WT mice under the same treatment conditions (*P* ≤ 0.05 and 0.001, respectively); there was no statistically significant difference in microglial activation between WT and C1q-Flox glioma-bearing mice receiving 0 Gy. Non-cancer C1q-Flox mice receiving RT-TMZ also had significantly lower expression of CD68-Iba compared to their WT counterparts (*P* ≤ 0.001).

WT mice with CT2A cancer induction receiving either 0 Gy, 9 Gy, or RT-TMZ had significantly higher microglial expression of C5aR1 compared to controls (*P* ≤ 0.0001 for all comparisons, **Fig. 3C, c1**). In contrast, C5aR1-Iba immunoreactivity was significantly lower in cancer-bearing C1q-Flox mice receiving either 0 Gy, 9 Gy, or RT-TMZ compared to WT mice with the same treatment paradigm (*P* ≤ 0.01, 0.0001, and 0.01, respectively). Microglial C5aR1 was also significantly elevated in non-tumor-bearing WT mice treated with chemoradiotherapy compared to untreated WT, and that increase was abrogated in the absence of C1q (C1q-Flox + RT-TMZ group, *P* ≤ 0.0001).

### C1q depletion in microglia preserves synaptic integrity of hippocampus post-chemoradiotherapy

Excessive C1q-associated synaptic pruning by microglia has been highly correlated with synaptic loss observed following radiotherapy (4, 5). Thus, we investigated whether microglia-selective knockdown of C1q preserves synaptic integrity in the hippocampus of tumor-induced mice receiving either radio- or chemoradiotherapy, as well as in cancer-free mice treated with the chemoradiotherapy (**Fig. 4**). Immunoreactivity of synaptic vesicle protein glycoprotein 2A (SV2a) was significantly reduced in the hippocampal molecular layer of WT tumor-bearing mice receiving 0 Gy, 9 Gy, or RT-TMZ when compared to controls (*P* ≤ 0.0001, **Fig. 4A**); SV2a expression also reduced significantly in the non-tumor WT + RT-TMZ treatment group (*P* ≤ 0.0001). CT2A-positive C1q-Flox mice treated with 0 Gy, 9 Gy, or RT-TMZ had significantly higher SV2a expression in the molecular layer than their WT counterparts (*P* ≤ 0.001, 0.001, and 0.01, respectively), as did RT-TMZ-treated C1q-Flox mice without cancer (*P* ≤ 0.0001). We observed similar synaptic loss and preservation in the CA1 region of the hippocampus (**Fig. 4B**). Compared with controls, all WT treatment groups (CT2A + 0 Gy, CT2A + 9 Gy, RT-TMZ, and CT2A + RT-TMZ) showed significantly reduced SV2a immunoreactivity (*P* ≤ 0.0001). Synaptic density was significantly higher in the CA1 of 0 Gy, 9 Gy, and RT-TMZ-treated cancer-bearing C1q-Flox mice compared to the equivalent WT treatment groups (*P* ≤ 0.001, 0.0001, and 0.0001, respectively). C1q-Flox + RT-TMZ mice also had higher SV2a expression in the CA1 compared to WT + RT-TMZ (*P* ≤ 0.0001).

**Figure 4.**
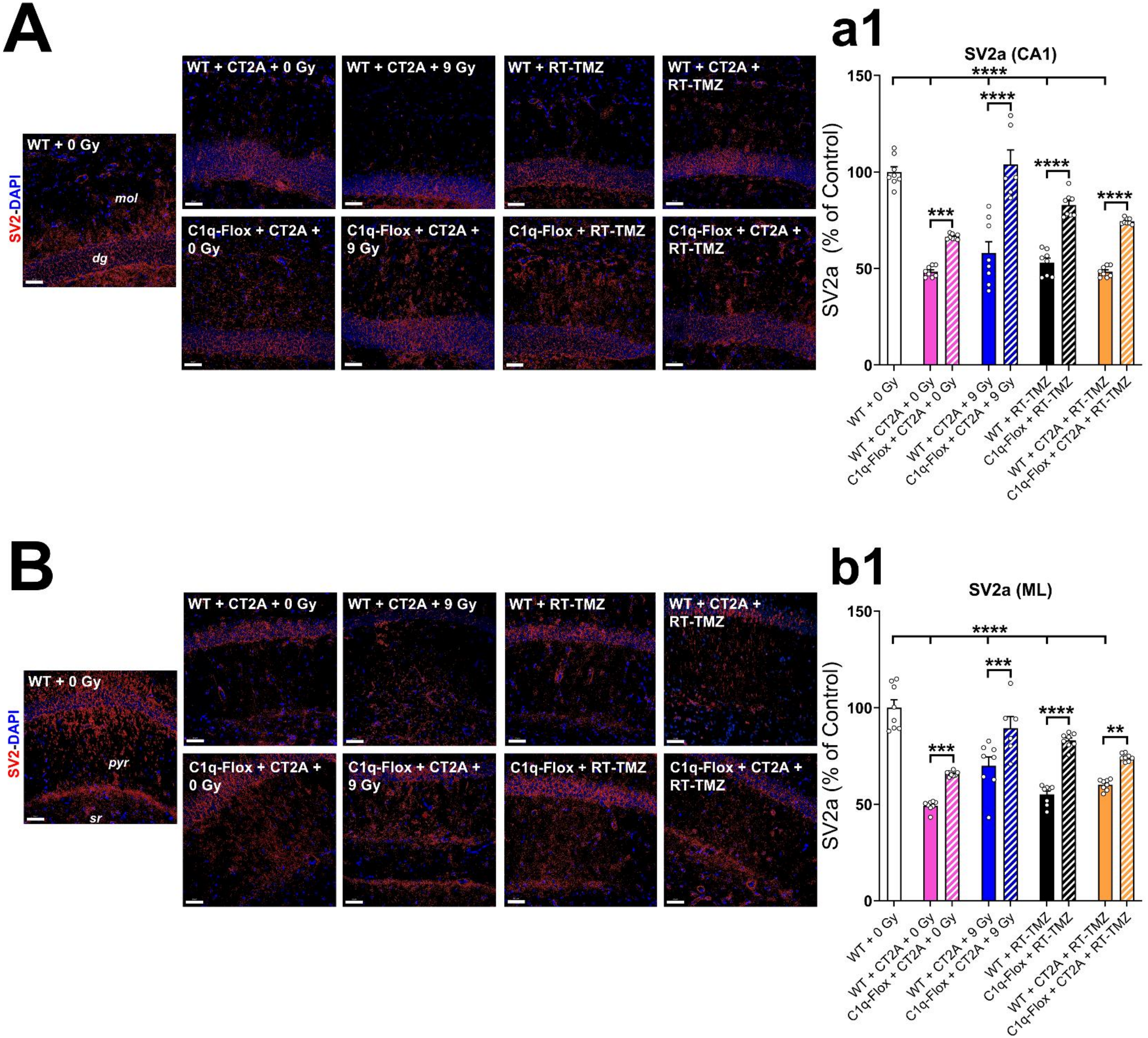
C1q depletion in microglia preserves synaptic integrity of hippocampus post-chemoradiotherapy for glioma. Representative confocal micrographs and volumetric quantification of synaptic vesicle glycoprotein SV2 (red) with DAPI counterstain (blue) are shown for the molecular layer **(A, a1)** and CA1 **(B, b1)** of the hippocampus. Immunoreactivity of SV2 is normalized to control group (WT + 0 Gy). *Mol,* molecular layer; *dg,* dentate gyrus; *pyr,* pyramidal layer; and *sr,* stratum radiatum. Data are presented as Mean ± SEM (*N* = 3-4 mice/group), ANOVA, and Bonferroni’s planned multiple comparison test. *, *P* ≤ 0.05; **, *P* ≤ 0.01; ***, *P* ≤ 0.001; ****, *P* ≤ 0.0001. Scale bar, 50 µm **(A-B)**.

### Microglia-selective deletion of C1q induces neuroprotective gene signatures in the irradiated brain

To identify treatment-associated transcriptional changes, we performed differential gene expression (DEG) analysis of hippocampal tissue using NanoString nCounter profiling. Compared with untreated WT controls, RT-TMZ treatment in non-cancer mice resulted in significant upregulation of genes associated with inflammatory signaling, complement activation, DNA damage, and cellular stress responses, including *S1pr3, Mpeg1, Fcrls, Clec7a, Cd68, Fcgr2b, C1qa, C4a, C3ar1, Lilrb4a, Ms4a4a, Mgmt,* and *Cdkn1a*, while *Tnfrsf25, Lag3,* and *Arc* were significantly downregulated (**Fig. 5A**). In C1q-Flox mice exposed to RT-TMZ, selected upregulated genes included *Camk4, Dlg1, Clstn1, Gria4, Grm3, Itgav, Flt1, Bcl2,* and *Mapk12*, highlighting changes in neuronal signaling, vascular regulation, and cellular stress pathways (**Fig. 5B**). In tumor-bearing mice receiving RT-TMZ, C1q knockdown was associated with increased expression of *Eef2k, Fos Fbln5, Tgm2, Hells, Slc2a1, Icam2, Siglecf, Jam2, Pik3ca, Nostrin, Tie1* and *Tlr4* (**Fig. 5C**), indicating changes in vascular and endothelial signaling, extracellular-matrix remodeling, metabolic adaptation, and cellular stress-response pathways, In contrast, 9 Gy irradiation, *Ctse, Trem1,* and *Il1r2* were increased and *Cx3cr1, C1qa,* and *Cd74* were reduced (**Fig. 5D**). Furthermore, compared with WT 0 Gy controls, C1q-Flox mice receiving RT-TMZ showed significant upregulation of genes associated with interferon/immune signaling (*Cxcl10, H2-T23*), cytoskeletal and immune-cell remodeling (*Fscn1*), inflammatory and metabolic stress responses (*Steap4*), extracellular-matrix/vascular signaling (*Itgav*), and DNA-damage repair (*Mpg*) (**Suppl. Fig. S2A**). These DEG identified distinct sets of treatment-responsive genes associated with inflammatory, stress, neuronal, vascular, and immune-related pathways in microglia-selective C1q knockdown mice, following cranial RT.

**Figure 5.**
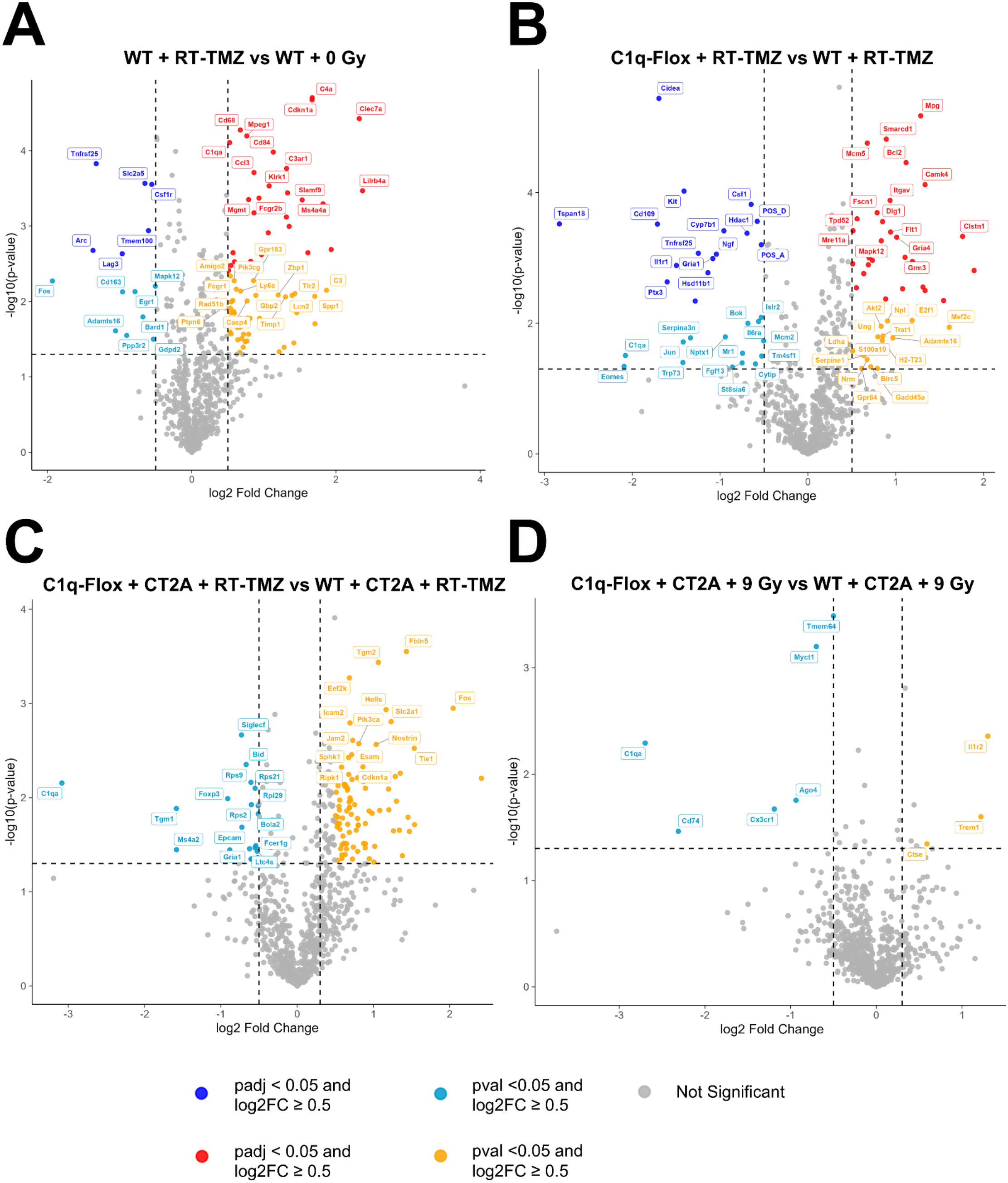
Gene expression analysis of Microglia-selective knockdown of C1q against glioma chemoradiotherapy. Volcano plots depict differential gene expression across the experimental groups: **(A)** WT + RT-TMZ, **(B)** C1q-Flox + RT-TMZ, **(C)** C1q-Flox + CT2A + RT-TMZ, **(D)** C1q-Flox + CT2A + 9 Gy, each compared with their corresponding controls: WT + 0 Gy, WT + RT-TMZ, WT + CT2A + RT-TMZ, WT + CT2A + 9 Gy with each point representing an individual gene. The x-axis corresponds to the log2 fold change (magnitude of expression difference between conditions), while the y-axis corresponds to the –log10 of the adjusted P-value. Significance thresholds used were: p_adj_ < 0.05 and log2FC ≥ 0.5 considered as Benjamini-Hochberg method/FDR; p_val_ <0.05 and log2FC ≥ 0.5 considered not FDR significant but Welch’s t test. Downregulated genes are further to the left (darker blue and lighter blue), while upregulated genes are further to the right (Red and yellow). Higher –log10P values indicate higher statistical significance in gene expression. Red: Strongly upregulated, FDR-significant. Blue: Strongly downregulated, FDR-significant.

To extend the differential expression findings and determine how treatment-associated changes were distributed across major neural and immune-associated transcriptional programs, we examined cell type associated gene signatures using hierarchical clustering. The heatmaps (**Fig. 6A**) revealed distinct patterns across microglial/myeloid, astrocytic, T cell, oligodendrocyte, complement, and synaptic gene modules. Several genes showed relatively high expression (row Z-score > 1) in the C1q-floxed RT-TMZ group, including *Cd300lf, Fcer1g, Siglec1, Gpr84,* and *Csf1* within the microglial/myeloid module; *Gfap* and *S100b* within the astrocytic module; *Plp1, Mobp,* and *Mog* within the oligodendrocyte module; and *Dlg1* and *Homer1* within the synaptic module. These transcriptional changes were consistent with the IHC findings, in which microglia-selective C1q depletion reduced astrocytic C3 and microglial CD68 immunoreactivity compared with WT mice following 9 Gy irradiation or RT-TMZ treatment, while preserving SV2a^+^ synaptic density in both tumor-bearing and non-tumor conditions. Conversely, in the CT2A-bearing cohorts, a distinct cell type–associated transcriptional pattern emerged, with higher relative expression predominantly observed in the WT CT2A + 9 Gy and C1q floxed CT2A + 9 Gy groups compared with their corresponding RT-TMZ-treated groups. This response included microglial/myeloid-associated genes such as *Fcgr3, Cd300lf, Hcar2,* and *Cd14*, astrocyte-associated *Gja1*, and the T cell-associated gene *Lag3*, together with changes in oligodendrocyte-associated genes and complement-related transcripts, including components of the *C1q/C3* pathway. These transcriptional patterns were consistent with the IHC findings showing increased astrocytic C3 and microglial CD68/C5aR1 immunoreactivity in WT CT2A-bearing mice following 9 Gy or RT-TMZ treatment.

**Figure 6.**
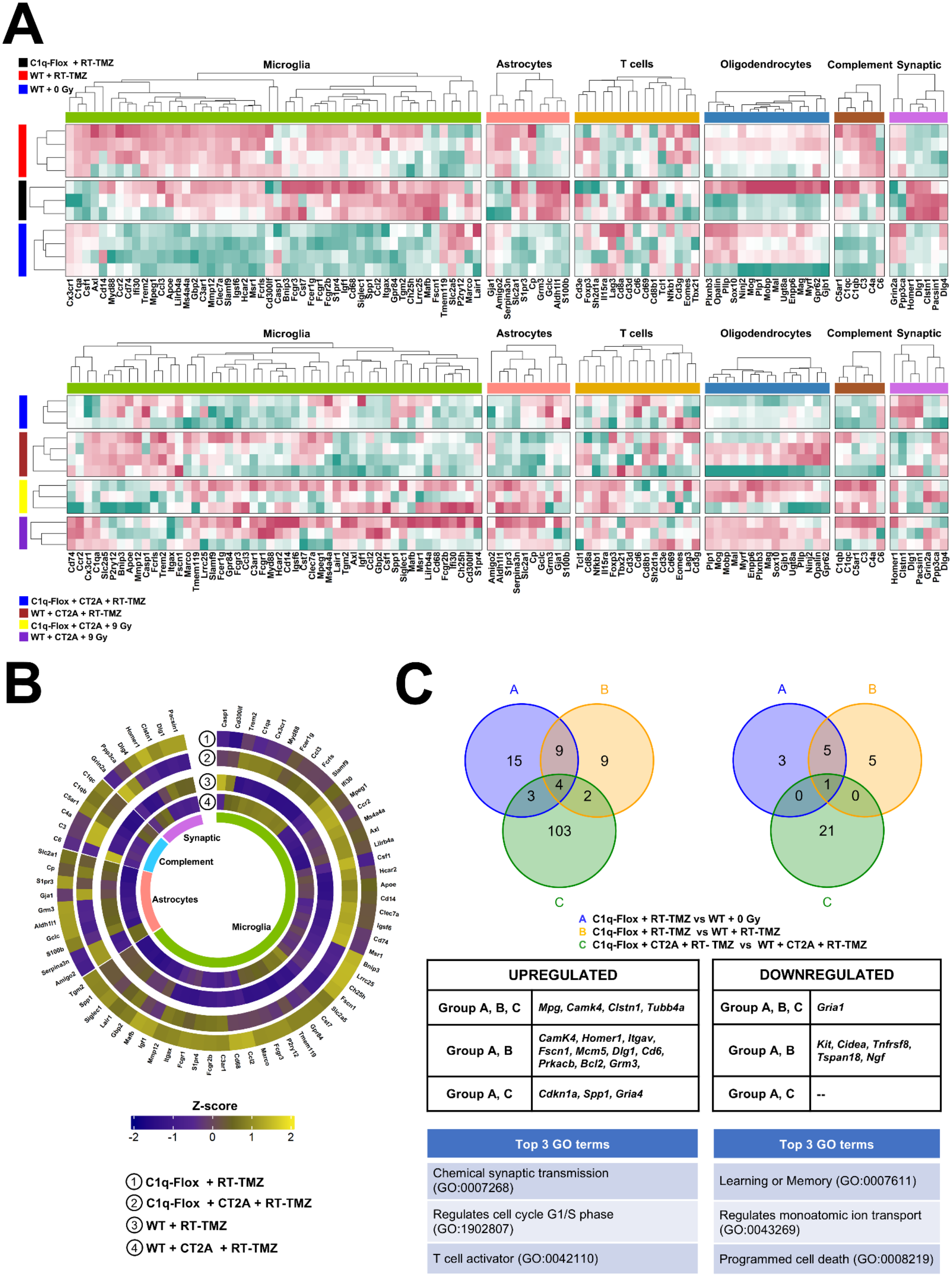
Gene ontology analysis of transcriptional signatures following microglia-selective C1q knockdown in a mouse model of glioma chemoradiotherapy. **(A)** Heatmap showing log2 fold changes of cell type-specific genes: Microglia, astrocytes, T cells, Oligodendrocytes, Complement, Synaptic markers across WT + RT-TMZ, C1q-Flox + RT-TMZ, WT + 0 Gy, C1q-Flox + CT2A + RT-TMZ, WT + CT2A + 9 Gy, WT + CT2A + RT-TMZ, C1q-Flox + CT2A+ 9 Gy. Log2 fold changes were calculated from mean normalized log2-transformed expression values for each experimental group. Red indicates increased expression, blue indicates decreased expression, and white indicates minimal change relative to the corresponding control group. **(B)** Circular heatmap showing normalized NanoString cell type specific gene-expression profiles across four experimental conditions: C1qFlox + RT-TMZ, C1q-Flox + CT2A + RT-TMZ, WT RT-TMZ, and WT + CT2A + RT-TMZ. Biological replicates were averaged within each experimental group prior to visualization (C1q RT-TMZ, n = 3; C1q + CT2A + RT-TMZ, n = 3; WT RT-TMZ, n = 4; WT + CT2A + RT-TMZ, n = 4). Selected genes were organized into four cell type–associated or functional categories: microglia/myeloid, astrocytes, complement, and synaptic signaling. Genes represented in more than one category were assigned to a single primary category according to the predefined category hierarchy to prevent duplicate representation. Statistical significance was determined separately from the associated log2 fold-change and adjusted P-value analyses. **(C)** Venn diagrams showing overlap of upregulated and downregulated genes across experimental groups. Generated from the original normalized log2 expression matrix for the following four comparisons: C1q-Flox + RT-TMZ vs WT + 0 Gy (blue), C1q-Flox + RT-TMZ vs WT + RT-TMZ (Yellow), C1q-Flox + CT2A + RT-TMZ vs WT + CT2A + RT-TMZ (green). For each gene, differential expression was calculated as the difference in mean normalized log2 expression between Group A and Group B (log2FC = mean (Group A) – mean (Group B)), and significance was assessed using a Welch’s t-test. Raw p-values were adjusted for multiple comparisons using the Benjamini–Hochberg false discovery rate (FDR) method. Genes were included in the Venn diagrams if they met either of the following criteria: FDR-significant (p_adj_ < 0.05 and |log2FC| ≥ 0.5) or Welch’s test (p_val_ < 0.05 and |log2FC| ≥ 0.5). The upregulated Venn diagram includes genes with log2FC ≥ 0.5, whereas the downregulated Venn diagram includes genes with log2FC ≤ −0.5. The table represents the intersected genes shown in the Venn diagram and associated Gene Ontology enrichment analysis.

To integrate these observations across experimental conditions, we next generated a circular heatmap combining microglial/myeloid, astrocytic, complement, and synaptic gene signatures across non-cancer and cancer-bearing C1q-Flox and WT backgrounds receiving RT-TMZ or 0 Gy and vehicle treatments (**Fig. 6B**). This representation enabled simultaneous comparison of coordinated transcriptional changes across the four treatment conditions and highlighted treatment- and C1q knockdown-associated differences in genes such as *C1qa, C3ar1, Gpr84, Hexb,* and *Cd74*, together with broader changes in astrocytic and synaptic transcripts.

We next sought common transcriptional responses across the irradiated C1q-Flox and WT experimental groups. Venn analysis (**Fig. 6C**) identified *Mpg, Camk4, Clstn1,* and *Tubb4a* as commonly upregulated across all three comparisons, with Gene Ontology analysis highlighting processes related to chemical synaptic transmission, G_1_/S cell-cycle regulation, and T cell activation. In contrast, *Gria1* was the only downregulated gene shared across all three groups, with associated Gene Ontology (GO) terms involving learning and memory, regulation of monoatomic ion transport, and programmed cell death. When comparing the upregulated genes across the four treatment groups, the largest numbers of uniquely upregulated genes were observed in C1q-Flox CT2A + RT-TMZ versus WT CT2A + RT-TMZ and in C1q-Flox RT-TMZ versus WT 0 Gy, whereas fewer unique genes were detected following 9 Gy irradiation. Furthermore, no upregulated genes were shared across all four datasets, suggesting the absence of a common transcriptional response across the treatment groups (**Suppl. Fig. S2B**). Together, these complementary analyses defined transcriptional patterns integrated across experimental conditions and identified shared biological processes underlying the treatment-associated gene expression changes and C1q knockdown-mediated modulation *in vivo*.

## DISCUSSION

Preserving cognitive function while maintaining effective tumor control and minimizing normal tissue toxicity remains an important goal in glioma treatment. Selectively targeting aberrant complement signaling in the CNS, while preserving its antimicrobial and reparative functions, represents a promising therapeutic strategy for neurodegenerative conditions, including cranial RT-induced neuroinflammation, excessive synaptic loss, and cognitive impairment (6, 16). In this study, microglia-selective deletion of the upstream classical complement cascade component C1q mitigated cancer-related cognitive impairments (CRCI) following cranial RT or combined chemoradiotherapy without affecting the therapeutic efficacy of a clinically relevant standard-of-care in an immunocompetent, orthotopic murine glioma model. CNS-specific ablation of C1q in microglia reduces neuroinflammation, including astrogliosis and microgliosis, and preserves hippocampal synaptic density, while gene expression analysis shows significant downregulation of gliosis and upregulation of neuroprotective and synaptic-function gene pathways. Neuroprotection in tumor-free mice receiving chemoradiotherapy further indicates that the neurocognitive benefit cannot be attributed solely to altered tumor progression. Together, these findings identify microglial C1q as a contributor to RT-induced brain injury and support further investigation of complement cascade-targeted therapies.

We previously demonstrated the neuroprotective benefits of microglia-specific C1q knockdown against radiation-induced cognitive decline (RICD) in a non-cancer murine model (4). The present study addresses two important translational considerations: whether protection persists in the tumor-bearing brain and whether it withstands combined chemoradiotherapy. Including a murine syngeneic glioma model allows evaluation within an intact immune system, whereas fractionated cranial RT with concomitant and adjuvant temozolomide incorporates key components of clinical glioblastoma treatment. C1q depletion in microglia did not affect tumor burden or survival in mice receiving 9 Gy or RT-TMZ compared with WT. Higher tumor burden in the C1q-Flox mice that received no radiation or chemotherapy had poorer survival than untreated WT. While C1q deposition within the tumor microenvironment has been associated with poorer prognosis (17, 18) perhaps due to the promotion of angiogenesis (19), its implication in brain cancer survival specifically is less clear. Jonsson and colleagues found that glioblastoma patients with lower circulating C1q levels in the blood had poorer prognosis (20), while previous studies suggest elevated glioma C1q expression correlates with reduced survival rate in low grade gliomas (21). Regardless, our findings indicate CNS C1q as a safe therapeutic node to protect from the brain cancer RT-induced normal tissue toxicity and cognitive decline, a primary focus of our approach.

The cellular source of CNS C1q supports this strategy. Our conditional deletion studies using the C1q-Flox mice identified microglia as the dominant source of brain C1q, with near-complete loss in the CNS despite minimal changes in the circulating C1q (13). This selective compartmentalization suggests that restricting intervention to microglia-derived CNS pools of C1q might reduce aberrant pro-inflammatory signaling while limiting interference with peripheral complement functions. Such selective deletion retains peripheral C1q functions, including apoptotic or dead cell clearance, immune regulation, and tissue remodeling through complement-dependent and independent mechanisms (6, 22). Our findings therefore support investigating selective modulation of microglial C1q rather than systemic or sustained C1q inhibition, which may carry greater risk without added neurocognitive benefit.

The complement cascade links RT-induced glial activation to synaptic loss through several distinct mechanisms (6, 23). Beyond triggering the classical complement pathway, C1q has complement-independent roles in immune regulation and tissue homeostasis (14). Direct synaptic tagging by C1q and microglia-mediated synapse elimination have been shown in the AD brain (12, 22). Moreover, radiation-induced downstream complement-associated synaptic elimination and anaphylatoxin receptor signaling (C5-C5aR1)-mediated pro-inflammatory microglial polarization and astrogliosis represent consequential mechanisms (5). Hinkle and colleagues demonstrated that RT-induced dendritic spine loss in male mice depends on complement receptor 3 (CR3), with marked sex differences in susceptibility (24). Moreover, pharmacologic modulation of CR3 with leukadherin-1 prevented dendritic spine loss and cognitive impairment after acute (10 Gy) cranial RT (15). These studies provide mechanistic and pharmacologic support for complement-targeted neuroprotection, yet they lack substantiation in a glioma radiotherapy model under clinical parameters.

The concomitant reductions in astrocytic C3d, microglial phagocytic marker CD68, and anaphylatoxin receptor C5aR1 immunoreactivity suggest that C1q modulates multiple components of the glial response to glioma treatment. These changes are consistent with attenuated complement-associated inflammation and lysosomal activation; however, these markers neither define a discrete glial state nor directly demonstrate downstream complement activity. Reduced C5aR1 immunoreactivity does not establish diminished C5a generation or receptor signaling. Nevertheless, these findings align with evidence that genetic deletion or pharmacological inhibition of C5aR1 preserves cognition and synaptic integrity post-cranial RT, including in glioblastoma-bearing mice, without detectably compromising the therapeutic efficacy of RT for tumor control (5). Collectively, these observations identify an upstream complement cascade component, C1q, and a downstream anaphylatoxin receptor, C5aR1, as potential therapeutic targets, although their relative contributions to RT-induced injury during chemoradiotherapy remain undetermined.

Preserved hippocampal SV2A immunoreactivity in the RT or RT-TMZ-exposed, cancer-bearing brains in the absence of C1q correlates with neurocognitive benefit and is consistent with reduced synaptic loss, as shown previously in the non-cancer C1q-Flox mice (4). One potential mechanism is that C1q deletion limits aberrant complement-associated synapse elimination, as shown in the AD models (12, 13). Supporting this possibility, microglia-specific C1q deletion in young-adult mice in an amyloidosis model reduced synaptic engulfment in selected brain regions and partially improved cognition without altering amyloid plaque burden (25). However, the contribution of complement to synapse elimination is context-dependent: developmental studies demonstrated C1q-dependent synapse elimination in the visual thalamus but not in the visual cortical layer examined (26). Thus, the present findings do not establish complement-mediated pruning as the definitive mechanism underlying synaptic or cognitive preservation. Moreover, SV2A immunoreactivity alone cannot distinguish preserved synapse number from altered SV2A abundance. Direct assessment of synaptic complement deposition, microglial engulfment of synaptic elements, and synaptic physiology will be necessary to determine if reduced complement-associated synapse elimination links C1q deletion to the neurocognitive improvement.

The hippocampal transcriptomic analyses following chemoradiation further suggest how microglial C1q depletion tempers the neuroinflammatory microenvironment in a clinically relevant glioma treatment model. Consistent with previous reports, cranial irradiation and chemoradiotherapy were associated with dysregulation of inflammatory, complement, and cellular stress-response pathways, along with reduced expression of the neuronal plasticity-associated gene *Arc* in the hippocampus (4, 27, 28). In contrast, increased expression of genes involved in neuronal and synaptic signaling in C1q-Flox mice compared to WT suggests preservation or recruitment of transcriptional programs associated with neuronal function. This observation is supported by earlier studies, demonstrating that microglia-selective C1q deletion or complement inhibition can reduce radiation- or disease-associated synaptic loss, neuroinflammation, and cognitive dysfunction (4, 12, 22). Cell type–associated signatures showed coordinated changes in glial, myelin, and synaptic biology. Together, the transcriptomic analyses indicate that microglia-selective C1q deletion reshapes the response to irradiation by engaging neuronal, immune, and cellular stress-related neuroprotective transcriptional programs.

We demonstrate that targeting the upstream node of the CNS complement cascade in the glioma-bearing irradiated brain prevented microglial activation, astrogliosis, and synaptic loss without interfering with the therapeutic efficacy of RT or RT-TMZ against glioma. Importantly, this approach prevents RT-induced cognitive impairment in both glioma-free and glioma-bearing brains. Although the syngeneic orthotopic murine model permits evaluation in an immunocompetent environment, it may not completely capture the molecular heterogeneity or evolving immune microenvironment of human glioblastoma. Moreover, C1q deletion preceded tumor implantation and treatment; thus, these findings establish a *proof-of-principle* protective approach rather than the efficacy of a clinically timed intervention. Indeed, acute clinical suppression of C1q is advantageous as it permits a restoration to homeostatic C1q levels after disease resolution. Likewise, bulk transcriptional profiling cannot resolve spatial and cell type-specific transcriptomic profiles. Future studies should evaluate pharmacologic C1q targeting after tumor establishment across syngeneic and genetic glioma models and directly measure microglial status and complement-mediated synaptic engulfment. Nonetheless, this work links microglial C1q to radiation-induced gliosis, neuroinflammation, synaptic loss, and cognitive dysfunction in the glioma-bearing brain. It also shows that this link can be disrupted without compromising the antitumor efficacy of RT or RT-TMZ. These data highlight the complexity of glial responses to cranial irradiation and support developing therapies that target specific branch points of the complement pathway in the CNS to protect cognition without compromising tumor control.

## Supporting information

Suppl. Resource Table 1

## ACKNOWLDEGMENTS

This work was supported by the U. S. National Institutes of Health (NIH, R01CA251110, R01CA262213, R01CA276212, and R21CA292148), American Brain Tumor Association Discovery (DG2000029), and the University of California Irvine (UCI) Chao Family Comprehensive Cancer Center (CFCCC) Pilot awards to M.M.A. The Edythe M. Laudati Memorial Fund supported A. J. T. We thank the UCI-CFCCC Genomics Research and Technology Hub (GRTH, supported by the NIH, P30CA062203). The content is solely the responsibility of the authors and does not necessarily represent the official views of the NIH.

## AUTHOR’S CONTRIBUTIONS

Conception and design: MMA.

Development of methodology: RPK, DS, SMEK, KL

Acquisition of data: RPK, DS, SMEK, KL

Analysis and interpretation of data: RPK, DS, MMA.

Writing, review and/or revision of the manuscript: RPK, DS, AJT, MMA.

Administrative, technical, or material support: RPK, AJT, MMA.

Study supervision: MMA

