## Supplementary material for "Microglia-selective knockdown of complement C1q mitigates glioma chemoradiation-induced cognitive impairment": Suppl. Fig. 1

### Supplemental Figure S1

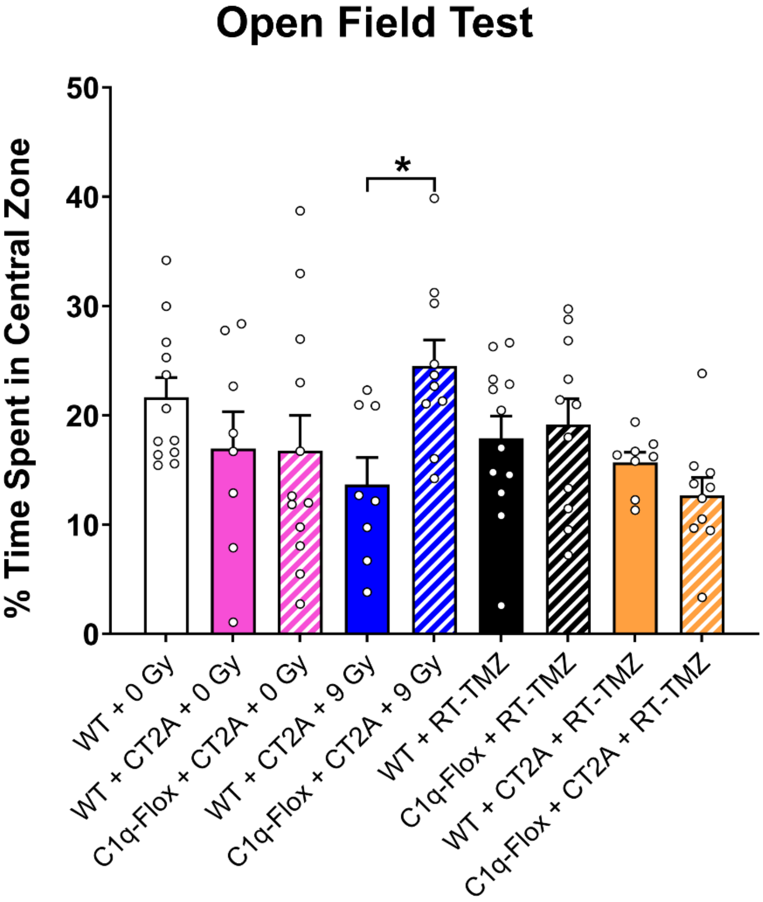



**Supplemental Figure S1.** Graphical comparison of percent time spent in central zone during the open field test (**OFT**), where the central zone is defined as the inner 30% area of the arena box. OFT assesses anxiety-like behavior during spontaneous exploration.

Data are presented as Mean ± SEM (N = 8-12 mice/group: males, $n$ = 6-8 per group; females, $n$ = 0-4 per group), ANOVA, and Bonferroni’s planned multiple comparison test. *, $P \le 0.05$; **, $P \le 0.01$; ***, $P \le 0.001$; ****, $P \le 0.0001$.
