## Supplementary material for "Microglia-selective knockdown of complement C1q mitigates glioma chemoradiation-induced cognitive impairment": Suppl. Fig. 2

### Supplemental Figure S2

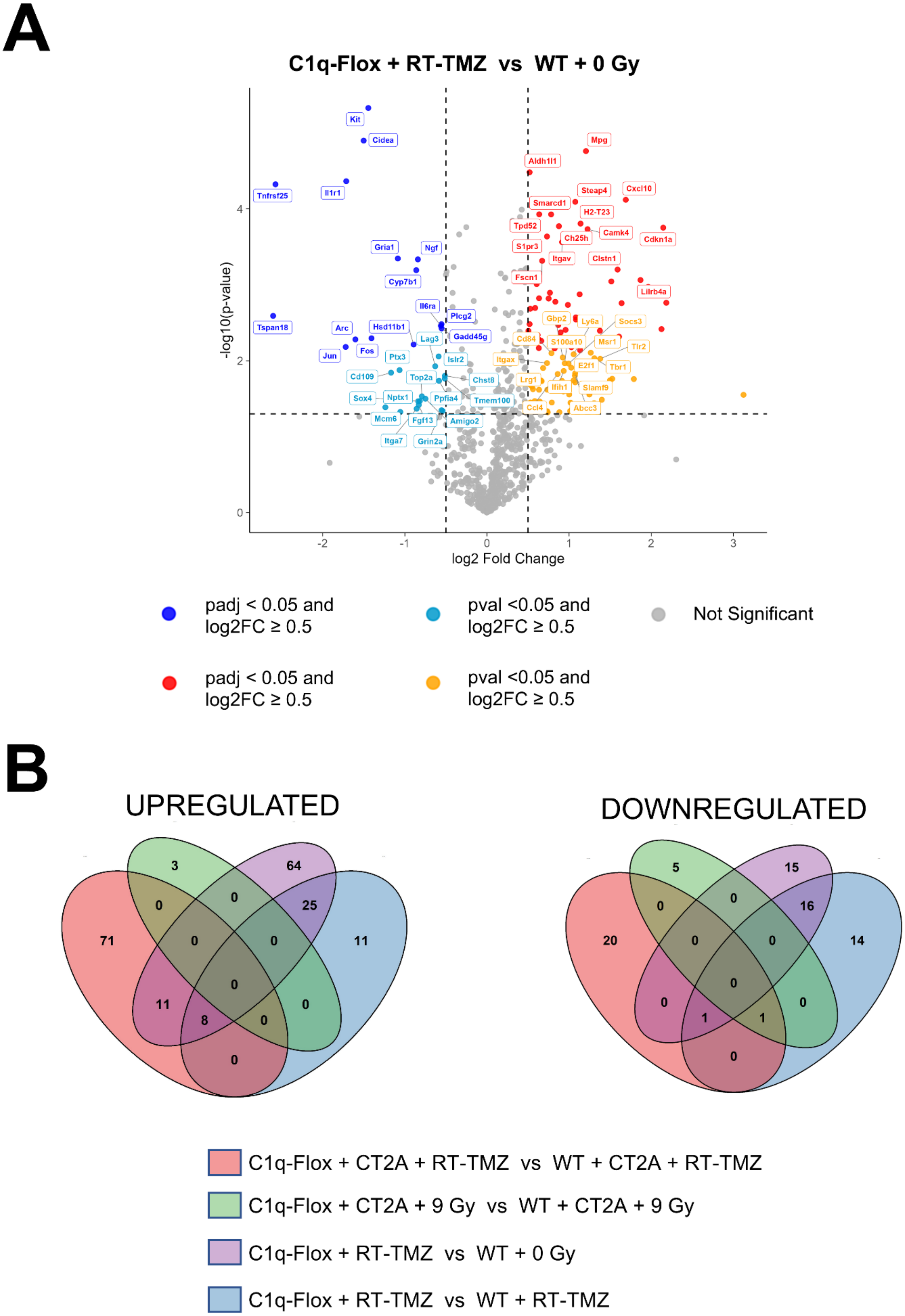

### Supplemental Figure S2

**(A)** Volcano plot depicts differential gene expression comparing C1q-Flox + RT-TMZ to WT + 0 Gy, with each point representing an individual gene.

**(B)** Venn diagram showing overlap of upregulated and downregulated genes across datasets:

C1q-Flox + RT-TMZ

C1q-Flox + CT2A + RT-TMZ

C1q-Flox + CT2A + 9 Gy

in comparison to WT + 0 Gy, WT+ CT2A+ RT-TMZ, WT+ CT2A+ 9 Gy.
