## Supplementary material for "Microglia-selective knockdown of complement C1q mitigates glioma chemoradiation-induced cognitive impairment": Suppl. Resource Table 1

**SUPPLEMENTAL RESOURCES TABLE**

| **REAGENT or RESOURCES** | **SOURCE** | **CATALOG** | **RRID** |
| --- | --- | --- | --- |
| **Antibodies** | | | |
| Goat anti-Mouse C3d | R&D Systems | AF2655 | AB_2066622 |
| Rabbit anti-GFAP | Biolegend | 840001 | AB_2565444 |
| Donkey anti-Goat AF 647 | FisherSci | A21447 | AB_2535864 |
| Donkey anti-Rabbit AF 488 | FisherSci | A21206 | AB_2535792 |
| Rat anti-Mouse CD68 | Bio-Rad | MCA1957 | AB_322219 |
| Rabbit anti IBA1 | Fujifilm | 019-19741 | AB_839504 |
| Goat anti-Rat AF 647 | Abcam | ab150159 | AB_2566823 |
| Goat anti Rabbit AF 488 | FisherSci | A11008 | AB_143165 |
| Rat anti-Mouse C5aR1 | Invitrogen | MA1-81761 | AB_929568 |
| Mouse anti-SV2 | DSHB | SV2 | AB_2315387 |
| Goat anti-Mouse AF 568 | Abcam | ab175473 | AB_2895153 |
| Normal Goat Serum | Jackson ImmunoResearch | 005-000-121 | AB_2336990 |
| **Experimental Model—Cell Lines** | | | |
| CT2A-Luc astrocytoma cells | Sigma-Aldrich | SCC195 | CVCL_ZJ60 |
| **Experimental Model—Organisms** | | | |
| C57BL/6J, mouse | Jackson Labs | 000664 | IMSR_JAX:000664 |
| C1qa^FL/FL^:Cx3cr1^CreERT2^, mouse | Dr. Andrea Tenner |  |  |
| **Chemicals, peptides, and recombinant proteins** | | | |
| Gibco™ DMEM (1X) + GlutaMAX™-I | FisherSci | 10-569-010 | n/a |
| Gibco™ FBS | FisherSci | 10-082-147 | n/a |
| Gibco™ TrypLE™ Express Enzyme | FisherSci | 12-605-010 | n/a |
| Gibco™ Hibernate™-A Medium | FisherSci | A1247501 | n/a |
| Gibco™ DPBS (no magnesium, no calcium) | FisherSci | 14-190-144 | n/a |
| Fluriso™ (isoflurane) Inhalation Anesthetic | MWI Health | 502017 | n/a |
| Betadine® Surgical Scrub | Patterson Veterinary | 07-836-3379 | n/a |
| Hydrogen Peroxide, 30% (Certified ACS) | FisherSci | H325-500 | n/a |
| Lactated Ringer | FisherSci | NC1926011 | n/a |
| Buprenorphine HCl (0.3 mg/ml) | Patterson Veterinary | 510088694 | n/a |
| VECTASHIELD® Antifade Mounting Media | VectaShield | H-1000-10 | n/a |
| D-Luciferin, sodium salt | GoldBio | eLUCNA | n/a |
| Heparin sodium salt porcine intestinal mucosa | Sigma-Aldrich | H3149 | n/a |
| Temozolomide | Selleckchem | S1237 | n/a |
| Gibco™ DPBS (10X), no calcium, no Mg^2+^ | FisherSci | 14-200-075 | n/a |
| Paraformaldehyde | Sigma-Aldrich | 158127 | n/a |
| Sucrose | Sigma-Aldrich | S7903 | n/a |
| Fisher Healthcare Tissue-Plus™ O.C.T. Compound | FisherSci | 23-730-571 | n/a |
| Tris-buffered Saline (10X TBS) | Bioland Scientific | TBS01 | n/a |
| Triton™ X-100 Surfact-Amps™ Detergent | FisherSci | 85111 | n/a |
| Methanol | FisherSci | A412 | n/a |
| TWEEN® 20 | Sigma-Aldrich | 655204 | n/a |
| Bovine Serum Albumin | Sigma-Aldrich | 05470 | n/a |
| DAPI | FisherSci | D1306 | n/a |
| QIAzol Lysis Reagent (200ml) | Qiagen | 79306 | n/a |
| **Critical commercial assays** | | | |
| RNeasy Plus Universal Mini Kit | Qiagen | 73404 |  |
| nCounter Mouse Neuroinflammation | nCounter | XT-CSO-MNROI1-12 | SCR_021712 |
| **Software and algorithms** | | | |
| Living Image Software | Revvity | 128110 | SCR_014247 |
| Noldus EthoVisionXT 18 Tracking Software | Noldus | n/a | SCR_000441 |
| Imaris 10.0 | Oxford Instruments | n/a | SCR_007370 |
| nSolver software version 4.0 | nCounter | n/a | SCR_021712 |
| **Other** | | | |
| RC^2^ – Rodent Circuit Controller | VetEquip | 922100 | n/a |
| Ultra Precise Digital Just for Mouse Stereotaxic Instrument | Stoelting | 51730UD | n/a |
| Fisherbrand™ Sterile Alcohol Prep Pads | FisherSci | 22-363-750 | n/a |
| Feather™ Single-Use Scalpels | FisherSci | 08-927-5B | n/a |
| 10 µL Microliter Syringe Model 701 N | FisherSci | 14-824 | n/a |
| Pivetal® WebCryl™ Sutures, Size 6-0, 18” | Patterson Veterinary | 07-891-0161 | n/a |
| 3M™ Vetbond™ Tissue Adhesive Bottle | Patterson Veterinary | 07-805-5031 | n/a |
| Fisherbrand™ Superfrost™ Microscope Slides | FisherSci | 22-037-246 | n/a |
| IVIS^TM^ Lumina S5 *in vivo* Imaging System | Revvity | CLS148588 | SCR_027779 |
| SmART+ irradiator | Precision X-Ray | n/a | n/a |
| Noldus EthoVisionXT 18 Video Capture Hardware System | Noldus | n/a | SCR_004074 |
| Nikon AX/AX R Confocal Microscope | Nikon, Inc. | n/a | SCR_026538 |
| NanoDrop™ One/One^C^ Microvolume UV-Vis Spectrophotometer | ThermoFisher | ND-ONE-W | SCR_023005 |
| Bioanalyzer 2100 | Agilent Technologies | n/a | SCR_018043 |
